# A fine-scale test of the climatic variability hypothesis in blue tits (*Cyanistes caeruleus*) and great tits (*Parus major*)

**DOI:** 10.64898/2026.12.17.774832

**Authors:** Cesare Pacioni, Laura Dutrieux, Ran Xu, Pieter De Backer, Lucas Chojnacki, Wouter Maes, Luc Lens, Frederick Verbruggen, Diederik Strubbe

**Author notes:** Corresponding author: Cesare Pacioni. These authors contributed equally and share first authorship (Cesare Pacioni, Laura Dutrieux). These authors contributed equally and share senior authorship (Frederick Verbruggen, Diederik Strubbe).

## Abstract

Seasonal changes in temperature can drive reversible adjustments in avian metabolism, but the magnitude of these responses may depend on how variable the local thermal environment is. The climatic variability hypothesis (CVH) predicts greater physiological flexibility in more thermally variable environments, yet most tests have compared populations across broad climatic gradients. Forest structure can generate fine-scale and persistent microclimatic differences within the same regional climate, but whether such local thermal variation translates into differences in seasonal metabolic adjustment remains poorly understood. We tested whether the CVH operates at fine spatial scales in blue tits (*Cyanistes caeruleus*) and great tits (*Parus major*) across five deciduous forests in Flanders, Belgium. Forest structural complexity was quantified using UAV-borne LiDAR, while local air temperatures were recorded continuously from autumn through winter and basal metabolic rate (BMR) was measured overnight using open-flow respirometry. Structurally more complex forests tended to experience narrower daily thermal ranges (DTR), although the relationship was uncertain given the small number of forests. Seasonal changes in whole-organism BMR varied among forests, but showed no clear association with DTR in either species. In blue tits, the relationship was near zero, whereas in great tits it was negative but uncertain. These findings suggest that the relatively small microclimatic differences generated by forest structure within a single regional climate may be insufficient to elicit detectable differences in seasonal BMR flexibility. Our study therefore provides a fine-scale field test of the CVH and highlights the importance of spatial scale and thermal-gradient magnitude in shaping physiological responses to environmental variability.

## 1. Introduction

The climatic conditions experienced by animals can differ substantially from those represented by standard weather stations or coarse-resolution climatic datasets, particularly because local vegetation, topography and surface properties generate fine-scale microclimatic variation (Maclean et al., 2021; Kemppinen et al., 2024; De Frenne et al., 2025). Forest canopies are particularly important in this respect, as they generally reduce daytime heating, moderate temperature extremes and partly decouple understory conditions from the surrounding macroclimate (De Frenne et al., 2019; Zellweger et al., 2019). Importantly, this buffering capacity depends not only on the presence of forest cover but also on forest structure, including canopy closure, vertical complexity, leaf area and stand density (Ehbrecht et al., 2019; Zellweger et al., 2019; Mwamulima et al., 2025). For example, canopy density, vertical stratification and three-dimensional structural heterogeneity can influence radiation penetration, with structurally heterogeneous stands often exhibiting smaller diurnal temperature ranges (Ehbrecht et al., 2019; Zellweger et al., 2019; De Frenne et al., 2021). Consequently, animals occupying different forest stands within the same regional climate may nevertheless experience consistently different thermal environments. Although microclimatic buffering in deciduous forests is generally strongest during the growing season, when foliage reduces incoming solar radiation, forest structure can remain relevant during autumn and winter. Even after leaf fall, the remaining woody canopy architecture, tree stems and understory vegetation may influence radiation exchange and wind exposure, contributing to differences in near-ground thermal conditions among stands. Indeed, studies in European deciduous forests have demonstrated that microclimatic buffering persists outside the growing season, although its magnitude and underlying drivers vary seasonally (Zellweger et al., 2019; Wei et al., 2025). Understanding whether such fine-scale microclimatic variation translates into physiological differences is increasingly important for linking habitat structure to organismal responses to environmental change.

One mechanism by which endotherms can respond to changing environmental conditions is phenotypic flexibility, defined as a reversible adjustment of a phenotype in response to changing ecological or energetic demands (Piersma & Drent, 2003). In small birds, cold exposure increases the energetic requirements of maintaining a stable body temperature, and seasonal acclimatization commonly involves adjustments in metabolic traits (McKechnie, 2008; Swanson, 2010; Swanson & Vézina, 2015). Basal metabolic rate (BMR) is the minimum maintenance metabolism of a resting, postabsorptive endotherm measured within its thermoneutral zone. Rather than being a fixed species characteristic, BMR is a flexible physiological trait that can respond to environmental temperature over seasonal and shorter timescales (McNab, 1997, 2002; McKechnie, 2008). Seasonal changes in BMR are common in small temperate birds, although their magnitude and even direction vary substantially among species, populations and climatic contexts (Liknes et al., 2002; McKechnie, 2008; Swanson, 2010; Smit & McKechnie, 2010; Pacioni et al., 2023; González-Medina et al., 2023). Even over relatively short time periods, recent thermal conditions can contribute to variation in BMR. In great tits (*Parus major*), winter BMR increased following colder minimum temperatures during the preceding week (Broggi et al., 2007), while across 134 tropical bird species, mass-adjusted BMR was associated with thermal conditions experienced during the week preceding measurement, particularly the weekly temperature range (Bushuev et al., 2021). Such variation suggests that metabolic phenotypes may respond not only to broad seasonal change, but also to the particular thermal environments experienced by individuals and populations.

The expectation that environmental variability should favor greater physiological flexibility is formalized by the climatic variability hypothesis (CVH; Gaston & Chown, 1999; Cavieres & Sabat, 2008). Within a physiological framework, the CVH predicts that organisms experiencing more variable environments should exhibit greater phenotypic flexibility, because a fixed phenotype is less likely to remain optimal as environmental conditions change. Rufous-collared sparrows (*Zonotrichia capensis*) from more seasonally variable environments showed greater BMR responses to thermal acclimation than birds from a comparatively stable environment (Cavieres & Sabat, 2008). Dark-eyed junco (*Junco hyemalis*) populations originating from thermally more heterogeneous environments exhibited greater flexibility in thermogenic capacity (summit metabolic rate rather than BMR), both in the field and under common-garden acclimation, and showed associated genetic variation, providing intraspecific support for an association between environmental heterogeneity and physiological flexibility (Stager et al., 2021). Further support for the CVH comes from tropical birds in Vietnam, in which long-term individual repeatability of BMR was higher in a milder, more thermally stable environment than in a more thermally variable one (Bushuev et al., 2025). Nevertheless, support for the CVH is not universal. Studies across more restricted climatic gradients have reported weak or absent relationships for some metabolic traits, suggesting that the expression of the CVH may depend on the magnitude and scale of environmental variability being considered (Oboikovitz & Swanson, 2022; Swanson et al., 2023). Most physiological tests of the CVH have compared geographically separated populations or environments differing substantially in climate. Much less is known about whether the same principle operates at fine spatial scales, where organisms share the same regional climate but experience different local microclimates.

Oboikovitz and Swanson (2022) explored whether the CVH might extend to local microclimatic differences by comparing two sympatric bird species occupying contrasting habitats. They found greater thermal variability in the exposed habitats occupied by horned larks (*Eremophila alpestris*) than in the sheltered habitats occupied by house sparrows (*Passer domesticus*), accompanied by greater seasonal changes in whole-organism BMR in the former species. Although these findings were consistent with the predictions of the CVH, the comparison involved different species, making it difficult to disentangle microclimatic effects from species-specific differences. To avoid confounding species and habitat effects, an important next step is to examine within-species variation across habitats differing in their fine-scale thermal conditions. Forest ecosystems offer a suitable setting for this approach, as structural heterogeneity in the canopy and understory influences solar radiation, wind exposure and heat exchange, potentially generating differences in daily thermal variability among stands. Repeated exposure to greater daily temperature fluctuations may impose more variable thermoregulatory demands, potentially favouring greater flexibility in metabolic traits. Whether such differences in daily thermal variability translate into differences in seasonal BMR adjustment, however, remains unclear. Daily thermal range (DTR; Ehbrecht et al., 2019), defined as the difference between daily maximum and minimum temperature, provides a measure of within-day thermal variability. Previous research has linked environmental thermal heterogeneity to variation in thermogenic flexibility in wild birds (Stager et al., 2021). A fine-scale extension of the CVH therefore suggests that forest structural complexity may influence local thermal variability, which could, in turn, be associated with population-level seasonal changes in BMR.

Here, we tested whether the CVH extends to fine spatial scales by examining whether forest structural complexity predicts local thermal variability and whether this variation is associated with population-level seasonal changes in BMR in Eurasian blue tits (*Cyanistes caeruleus*) and great tits (*Parus major*). Because seasonal BMR adjustment may occur in either direction, we did not assume a priori that BMR would necessarily increase from autumn to winter. Instead, we examined whether signed autumn-to-winter BMR changes were associated with local daily thermal variability, while acknowledging that this approach does not directly quantify the absolute magnitude or capacity for physiological flexibility. As most individuals were sampled in only one season, these changes represent population-level seasonal differences rather than direct estimates of within-individual physiological flexibility. Population-level responses have previously been used to investigate associations between environmental variability and seasonal metabolic adjustment in the field (Stager et al., 2021), providing a useful approach for examining whether seasonal BMR responses vary across local thermal environments. Forest structural complexity was quantified using UAV-borne LiDAR, local temperatures were monitored from autumn to winter, and BMR was measured using overnight open-flow respirometry. Specifically, we asked (1) whether structurally more complex forests experience lower within-day thermal variability, predicting a negative relationship between LiDAR-derived structural complexity and daily thermal range (DTR), as greater forest structural heterogeneity can reduce diurnal temperature fluctuations (Ehbrecht et al., 2019). We then used the observed among-forest variation in DTR to ask (2) whether signed population-level seasonal BMR changes were associated with local thermal variability, providing a fine-scale test of one potential expression of the CVH (Cavieres & Sabat, 2008; Stager et al., 2021; Oboikovitz & Swanson, 2022). We therefore examined whether forests with larger DTR exhibited more positive or negative autumn-to-winter changes in whole-organism BMR, which reflects total maintenance energy expenditure. This relationship was evaluated separately in blue tits and great tits, providing a fine-scale test of whether climatic variability is associated with seasonal metabolic adjustment among neighbouring populations experiencing the same regional climate but different local thermal environments. To evaluate how any seasonal change in whole-organism BMR arose, we additionally examined seasonal changes in body mass and in BMR adjusted for body mass.

## 2. Materials and methods

### 2.1 Study system and plot selection

The study was conducted in five deciduous forest fragments in Flanders, Belgium. All forests have been continuously wooded since at least 1850 and occur on loam or sandy-loam soils. Forest area ranged from 4.39 to 17.47 ha. Based on 1991 – 2020 climatic records, mean temperatures in the region range from approximately 11.0 – 11.5 °C during autumn and 6.0 – 6.5 °C during winter, with corresponding seasonal precipitation totals of approximately 200 – 220 mm and 300 – 350 mm, respectively (Royal Meteorological Institute of Belgium [KMI], 2026). The five forests were selected from 19 forest sites previously characterized by Catfolis et al. (2023), in which forest structural complexity had been quantified using a field-based structural complexity index (SCI) integrating forest structure, woody and herbaceous vegetation, and dead wood. This existing SCI was used as a sampling framework to select forests spanning the available range of structural conditions, while also considering accessibility and landowner-permission constraints. Based on this index, two low-complexity, two high-complexity and one intermediate-complexity forest were selected. The design also represented the two dominant forest types in the original dataset, comprising two beech-dominated and three poplar-dominated forests. The selected forests were B2 (50.764040°N, 3.769928°E) and B5 (50.804270°N, 3.724162°E), dominated by European beech (*Fagus sylvatica*), and P1 (50.789859°N, 3.813036°E), P2 (50.777704°N, 3.777426°E) and P6 (50.914771°N, 4.124879°E), dominated by poplar (*Populus* spp.; see Catfolis et al., 2023), with areas of 5.94, 9.15, 7.87, 17.47 and 4.39 ha, respectively. Within each forest, a 1-ha core plot near the forest centre was used as the focal sampling unit. For the present study, forest structure within these focal plots was subsequently characterized using UAV-borne LiDAR. The LiDAR-derived structural-complexity metric was used in the analyses because it provided a continuous characterization of three-dimensional stand structure directly relevant to the hypothesized effects of forest structure on microclimatic variability. The field-based SCI and LiDAR metric were therefore used for different purposes: the former for site selection and the latter to characterize the structural gradient tested in the present study. The focal species were the Eurasian blue tit (*Cyanistes caeruleus*) and great tit (*Parus major*), two small forest passerines occurring across all five study sites.

### 2.2 Drone LiDAR and forest structural complexity

UAV LiDAR surveys were conducted between 19 and 23 March 2026, during the leaf-off period. Data were acquired using a DJI Zenmuse L2 LiDAR sensor mounted on a DJI Matrice 350 RTK UAV. The UAV was flown with RTK precision using the NTRIP Flepos network. The Zenmuse L2 operates at a laser pulse repetition frequency of 240 kHz and supports up to five returns per emitted pulse. In non-repetitive scanning mode, the sensor has a nominal field of view of 70° × 75° and a laser-beam divergence of 0.2 mrad horizontally and 0.6 mrad vertically, measured at full width at half maximum. At each plot, four consecutive oblique flight missions were conducted at 70 m above ground level and a flight speed of 5 m/s. The flight headings were rotated by 90° between consecutive missions, providing observations from opposing and orthogonal directions. The sensor was operated at an oblique angle of 20° from nadir and flight lines were planned with 50% lateral overlap. This multi-directional acquisition was intended to increase scan-angle diversity and improve the sampling of vertically and horizontally occluded canopy elements. Point density was calculated from the final cropped point cloud as the number of retained returns divided by the surveyed horizontal area. Plot-specific mean densities are reported in Table 1. To obtain a composite measure of forest structural complexity, we selected six ecologically interpretable LiDAR metrics: foliar height diversity, rumple index, standard deviation of vegetation height, 95th-percentile vegetation height, canopy cover and lower-canopy plant area index (1–7 m). Each metric was z-standardised across the five forest plots, and the six standardised values were averaged with equal weight to obtain a composite structural-complexity index. Higher index values indicated greater structural complexity. For regression analyses, this composite index was subsequently z-standardised across plots.

**Table 1.** Point density of the processed LiDAR point clouds.

| **Plot** | **Flight date** | **Mean density (points/m<sup>2</sup>)** |
|---|---|---|
| Beech-2 | 19/03/2026 | 6887 |
| Beech-5 | 19/03/2026 | 9535 |
| Poplar-1 | 19/03/2026 | 8950 |
| Poplar-2 | 19/03/2026 | 7168 |
| Poplar-6 | 23/03/2026 | 11898 |

#### 2.2.1. Point-cloud processing

Raw LiDAR observations were processed in DJI Terra at full point-cloud density and exported as LAS files. Each point cloud was subsequently cropped to the corresponding plot boundary with an additional 10 m buffer. Further processing and calculation of structural metrics were performed in R using the lidR package (Roussel et al., 2020), which provides functions for point classification, terrain modelling, height normalisation, canopy-height modelling and point-cloud metric extraction. Isolated noise was identified using an isolated-voxel filter with a voxel resolution of 0.40 m. Voxels containing no more than two points were classified as noise, and their points were removed. Ground classification was performed on last and single returns using the progressive TIN densification algorithm (Axelsson, 2000), with a 5 m seed-search resolution, maximum iteration angle of 30°, maximum iteration distance of 1 m and minimum point spacing of 0.2 m. A digital terrain model with a spatial resolution of 0.2 m was interpolated from classified ground returns using inverse-distance weighting of the five nearest neighbours, with a distance exponent of *p* = 2. Point heights were normalised by subtracting the corresponding terrain elevation from the elevation of each return. Structural voxel metrics were calculated using returns more than 1 m above the normalised ground surface. These returns were assigned to 0.05 × 0.05 × 0.05 m voxels, and the mean return height within each occupied voxel was retained. Consequently, subsequent height metrics were weighted by occupied voxels rather than by individual returns, reducing the influence of unequal numbers of returns within densely sampled canopy regions. Foliar height diversity was calculated from the frequency distribution of occupied-voxel mean heights among 0.50 m vertical strata:

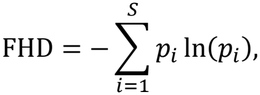

where *p_i_* is the proportion of occupied voxels occurring in vertical stratum *i*, and *S* is the number of occupied strata. This Shannon-entropy metric increases when occupied voxels are distributed more evenly among vertical strata. Height standard deviation was calculated as the sample standard deviation of occupied-voxel mean heights:

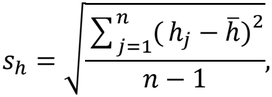

where ℎ*_j_* is the mean height of occupied voxel *j*, ℎ̅ is the mean of all occupied-voxel heights and *n*is the number of occupied voxels. The 95^th^-percentile height was the empirical 0.95 quantile of the same occupied-voxel height distribution, calculated using the type-7 quantile estimator in R. A canopy-height model was generated at 0.2 m resolution using the pit-free algorithm of Khosravipour et al. (2014). The algorithm constructs a series of Delaunay triangulations from returns above progressively higher height thresholds and combines the resulting surfaces to reduce artificial pits in the canopy model. The following height thresholds were used: 0, 2, 5, 10, 15, 20, 25 and 30 m. The maximum permitted triangle-edge lengths were unrestricted for the initial triangulation at the 0 m threshold and 1.5 m for triangulations above higher thresholds. Only the highest return per 0.2 m pixel was retained before triangulation. Canopy cover was calculated as the proportion of valid canopy-height-model cells with heights exceeding 1 m:

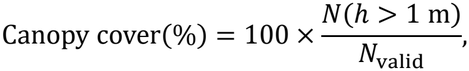

where *N*(ℎ > 1 m) is the number of valid cells exceeding the canopy-height threshold and *N*_valid_ is the total number of cells containing a finite canopy-height value. Canopy-surface complexity was quantified using the rumple index:

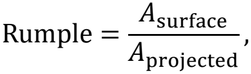

where *A*_surface_ is the three-dimensional surface area of the canopy-height model and *A*_projected_ is its horizontal projected area. For raster canopy models, lidR estimates surface area using the method of Jenness (2004). A horizontal surface has a rumple index of 1, whereas structurally more heterogeneous surfaces have values greater than 1. The metric is resolution-dependent and was therefore calculated consistently from the 0.20 m canopy-height model. Plant area density was estimated from all finite height-normalised returns using the gap-fraction method implemented by the lidR LAD function. Profiles were calculated using 0.2 m vertical layers, an extinction coefficient of *k* = 0.5 and a lower profile limit of 1 m. The method estimates the fraction of laser returns penetrating successive vertical layers and converts the logarithmic change in gap fraction into layer-specific plant area density according to a Beer–Lambert formulation (Bouvier et al., 2015). Plant area index over a vertical interval [*z*_1_, *z*_2_)was obtained by numerical integration of the plant area density profile:

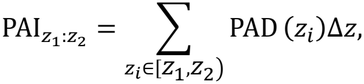

where PAD(*z_i_*) is the plant area density estimated for layer *i*, and Δ*z* = 0.20m. Lower-canopy PAI was defined as the integrated profile between 1 and 7 m and was additionally partitioned into 1–3, 3–5 and 5–7 m height intervals. Canopy-height models and height-normalised point-cloud cross-sections are provided in Figure S1 to illustrate horizontal and vertical differences in vegetation structure among the five study plots.

### 2.3 Microclimate measurements

To characterize local microclimatic conditions, two microclimate stations were installed near the centre of each forest plot, following De Frenne et al. (2025). Stations were placed as far as practicable from forest edges and close to one another within comparable local microhabitats. Installation took place between September and October 2025. Stations were kept active and in place until July 2026. Each station contained an iButton temperature and relative-humidity logger (iButtonLink Technology) at ∼1.5m above ground, which recorded ambient air temperature at 10-min intervals. The iButtons were covered with plastic radiation shields and oriented north to minimize direct solar radiation and associated measurement bias (De Frenne et al., 2025). Only air temperature was considered in the present study because the analyses focused specifically on thermal variability, with daily thermal range (DTR) defined a priori as the primary microclimatic variable for testing the climatic variability hypothesis. For each station and day, daily mean, minimum and maximum temperatures were calculated. Values from the two stations were subsequently averaged to obtain one daily plot-level estimate for each temperature descriptor. Occasional gaps in the temperature logger time series arose from logger-storage and logistical constraints. Missing daily values were estimated using ERA5-Land reanalysis data (Muñoz-Sabater et al., 2021). Daily mean, minimum and maximum 2-m air temperatures were extracted for each plot, and plot-specific calibration models were fitted using periods for which logger and ERA5-Land observations overlapped. Calibrated ERA5-Land estimates were then used to fill missing days. Agreement between logger and ERA5-Land temperature measurements was high across plots R^2^ = 0.94 – 0.98. DTR was calculated for each plot and day as DTR= T_max_ – T_min_. Mean DTR was then calculated separately for autumn and winter. Because the two seasons differed in monitoring duration (111 autumn days and 79 winter days), the final plot-level DTR was calculated as the average of the autumn and winter means, thereby giving equal weight to both seasons.

### 2.4 Bird capture

Blue tits and great tits were captured between 18 September 2025 and 9 March 2026 in each of the five forests using three 12-m mist nets with a 16 × 16 mm mesh. Birds captured between 18 September and 16 December 2025 were assigned to the autumn sampling period, whereas birds captured between 20 January and 9 March 2026 were assigned to the winter sampling period. Birds were attracted using playback, and captures were conducted during the morning, until ∼12:00/noon. No individuals showing a brood patch were captured, indicating that sampling took place outside the active breeding period. After capture, birds were temporarily placed in dark cloth bags and subsequently transferred to cages supplied with food and water ad libitum. Birds were transported to the laboratory at Ghent University’s Campus Ledeganck, where physiological measurements were conducted during the subsequent evening and night. Individuals were returned to their original capture sites the following morning. Age (adult/juvenile) and sex were recorded for each individual. Sex was determined from plumage in great tits and primarily through molecular sexing in blue tits (Supplementary material). Birds were individually ringed and weighed to the nearest 0.1 g.

### 2.5 BMR measurements

BMR (VO_2_) was measured overnight using a push, open-flow respirometry system, following Pacioni et al. (2023). Measurements were conducted overnight in darkness, beginning around sunset and continuing until approximately 07:00. Birds were individually placed in airtight 1.1-L metabolic plastic chambers housed inside a temperature-controlled cabinet maintained at 25 °C, within the thermoneutral zone reported for blue and great tits (Gavrilov & Dolnik, 1985; Broggi et al., 2007). Ambient air was supplied using two PP2 pumps (Sable Systems International) and distributed among channels using a FlowBar-8 mass-flow controller (Sable Systems International). Flow rate was maintained at 400 mL min-1 per chamber, in order to maintain a concentration of CO_2_ lower than 0.5%. Excurrent air was sequentially sampled using a Sable Systems multiplexer (RM-8) and analysed with a Field Metabolic System (FMS-3; Sable Systems International). The FMS-3 was calibrated weekly following the manufacturer’s procedures. The O_2_ analyser was spanned using dry air passed through Drierite, with the O_2_ span set to 20.940%. Water-vapour pressure was zeroed using dry gas. The CO_2_ analyser was zeroed using nitrogen and spanned using a certified 1% CO_2_ calibration gas. Approximately 200 mL min^-1^ of the excurrent flow was subsampled by the gas analyser. Flow rates were expressed at standard temperature and pressure (STP; 273.15 K and 101.325 kPa). Measurement cycles consisted of a 5-min baseline followed by 30-min recordings from each occupied chamber. An additional baseline was measured between the fourth and fifth individual when five or more birds were measured simultaneously. Raw respirometry traces were processed in ExpeData (Sable Systems International, release 1.9.27). O_2_, CO_2_ and water-vapour pressure were measured directly by the FMS-3. Raw traces were corrected for analyser lag and response characteristics in ExpeData prior to calculation of oxygen consumption. Gas concentrations were corrected for baseline drift, and oxygen consumption (VO_2_) was calculated following Lighton (2018). Food was unavailable during overnight respirometry, and the first two hours after chamber entry were excluded from analysis to reduce potential effects of handling stress and residual digestion. BMR was defined as the lowest visually identified stable 5-min segment of the respirometry trace after the initial 2-h exclusion period. No birds or respirometry traces were excluded from the analysis for technical reasons. Birds were weighed immediately before and after the overnight measurement to the nearest 0.1 g. For all mass-adjusted analyses, post-respirometry body mass was used rather than pre-respirometry mass because it most closely represented body mass at the time BMR was estimated. All capture, handling, sampling and laboratory procedures were approved by the Animal Ethics Committee of VIB–Ghent University under project EC2025-116, and fieldwork was conducted with permission from the respective landowners.

### 2.6 Statistical analyses

#### 2.6.1 General approach

Analyses addressed two research questions: (1) whether forest structural complexity predicts within-day thermal variability, and (2) whether population-level seasonal change in BMR increases with local thermal variability, as predicted by the CVH. Whole-organism BMR was used as the primary response variable, because it reflects total maintenance energy expenditure, the quantity relevant to coping with colder conditions. BMR adjusted for body mass was analysed in addition, to evaluate whether seasonal changes in BMR arose from changes in metabolic intensity or from changes in body mass. Because forest structural complexity and daily thermal range (DTR) were measured at the plot level, the five forests, rather than individual birds, were the independent replicates for analyses linking habitat structure, microclimate and seasonal metabolic adjustment (n = 5). Accordingly, analyses involving plot-level environmental predictors were interpreted primarily on the basis of effect sizes, confidence intervals, correlation strength and the consistency of relationships across sensitivity analyses, rather than statistical significance alone. DTR was defined a priori as the primary measure of thermal variability (Section 2.3). Analyses were conducted in R version 4.3.1 (R Core Team, 2023). Linear mixed-effects models were fitted using the lme4 (Bates et al., 2015) and lmerTest (Kuznetsova et al., 2017) packages, estimated marginal means and contrasts were obtained using emmeans (Lenth et al., 2023), and data manipulation and visualisation were performed using tidyverse packages (Wickham et al., 2019). Where conventional hypothesis tests were reported, α was set at 0.05. Model assumptions for the primary mixed-effects models were assessed visually using residual-versus-fitted plots to evaluate homogeneity of residual variance and normal Q–Q plots to assess residual normality (Zuur et al., 2010). Model convergence was assessed from the optimiser output, and singularity was evaluated using isSingular in the lme4 package.

#### 2.6.2 Forest structure and thermal variability (research question 1)

We predicted that structurally more complex forests would experience a narrower daily thermal range. This was tested using linear regression, with mean DTR (the equal-weight mean of autumn and winter DTR; Section 2.3) as the response variable and the LiDAR structural-complexity index as the predictor. For this regression, the index was z-standardised (mean = 0, SD = 1 across the five study forests), so that the regression coefficient represents the change in DTR associated with a one-standard-deviation increase in structural complexity; the index was retained on its original scale for descriptive presentation and correlation analyses. Pearson and Spearman correlations were also calculated. Seasonal consistency in DTR among forests was assessed by correlating autumn and winter DTR, and the relationship between structural complexity and DTR was additionally examined separately for autumn and winter. Given the small number of independent forests (n = 5), sensitivity to individual plots was assessed using leave-one-plot-out analyses, in which the regression was repeated after sequentially excluding each forest.

#### 2.6.3 Overall seasonal variation in BMR

For descriptive context, we first evaluated whether BMR changed between autumn and winter across all forests, using pooled linear mixed-effects models including both species. Whole-organism BMR was modelled as a function of species, season and their interaction. In the corresponding mass-adjusted model, BMR and post-respirometry body mass were natural-log transformed to account for their expected allometric relationship, and log body mass was centered within species, so that its effect represented variation in body mass among individuals of the same species rather than differences in average body size between blue tits and great tits. A species × body-mass interaction was initially tested to assess whether the allometric relationship differed between species. As there was no evidence for different slopes, a common within-species body-mass slope was retained in all subsequent mass-adjusted analyses. Models used to assess whether the BMR–body-mass slope differed between species were fitted by maximum likelihood, whereas final mixed-effects models were fitted by restricted maximum likelihood. A complementary mass-adjusted model additionally included plot as a fixed effect, and a further sensitivity model included sex and age as covariates.

#### 2.6.4 Estimating seasonal BMR change within each forest

To obtain the response variable for research question 2, population-level seasonal BMR change was estimated for each forest, separately for blue tits and great tits. Because only seven individuals were recaptured across seasons, these estimates primarily represent differences between the autumn and winter samples within each forest rather than repeated within-individual measures of phenotypic flexibility. For each species, log-transformed whole-organism BMR was modelled as a function of plot, season and the Plot × Season interaction, the latter allowing the seasonal change to differ among forests; the corresponding mass-adjusted models additionally included species-centered log post-respirometry body mass. Capture session, defined by the combination of plot and capture date, was included as a random intercept to account for potential non-independence among birds captured and measured during the same sampling session (Eichhorn et al., 2019). When this random effect resulted in a singular or non-convergent fit, the corresponding model was fitted as a linear model without the random intercept. For the whole-organism BMR analysis, the blue tit model was singular because the estimated variance among capture sessions was zero, whereas the great tit model retained the CaptureSession random intercept. Individual identity was not simultaneously included in the random-effects structure because only seven individuals were recaptured, and models containing both individual identity and capture session resulted in unstable model fitting and residual-variance collapse. Estimated marginal means were obtained for each Plot × Season combination (for mass-adjusted models, at the species-specific mean post-respirometry body mass), and seasonal BMR change for each forest was defined as the winter-minus-autumn contrast in log BMR. These contrasts were back-transformed to obtain winter/autumn BMR ratios and corresponding percentage changes in BMR, together with 95% confidence intervals (Table S2). No adjustment for multiple comparisons was applied because these plot-specific contrasts represented predefined seasonal comparisons rather than a post-hoc set of pairwise tests.

#### 2.6.5 Thermal variability and seasonal BMR change (research question 2)

Under the CVH, populations experiencing greater thermal variability are expected to exhibit greater seasonal metabolic adjustment. We therefore investigated whether variation in DTR among forests was associated with differences in autumn-to-winter BMR change. Seasonal BMR change was expressed as the signed log-transformed winter-to-autumn BMR ratio, allowing us to examine whether the direction and size of seasonal differences varied systematically with DTR, without directly estimating the absolute capacity for physiological flexibility. This primary test of the small-scale CVH related the plot-specific seasonal changes in whole-organism BMR (Section 2.6.4) to mean DTR, separately for blue tits and great tits, with forest plot as the inferential unit (n = 5 per species). In a comparable two-stage analysis, Stager et al. (2021) related taxon-specific estimates of thermogenic flexibility measured in the field to thermal heterogeneity across five junco taxa. Unweighted linear regression was used as the primary analysis, while Pearson and Spearman correlations were calculated to describe linear and rank-based associations, respectively. Sensitivity to individual forests was assessed using leave-one-plot-out analyses, in which the regression was repeated after sequentially excluding each plot. Because the unweighted regression treats all plot-specific estimates as equally precise, inverse-variance-weighted regressions were fitted as an additional sensitivity analysis, using the inverse squared standard error (1/SE^2^) of each plot-specific seasonal BMR-change estimate as weights, such that more precisely estimated responses received greater weight.

#### 2.6.6 Complementary and exploratory analyses

To evaluate whether seasonal changes in BMR arose from changes in metabolic intensity or in body mass, plot-specific seasonal changes in mass-adjusted BMR and in post-respirometry body mass were related to mean DTR using the same plot-level approach, including the sensitivity analyses described in Section 2.6.5 (Tables S4, S6). To explore whether aspects of thermal variability other than within-day range were associated with seasonal BMR change, three secondary measures capturing seasonal and among-day rather than within-day variability (the autumn–winter contrast in mean temperature, the day-to-day standard deviation of daily mean temperature, and the total span of thermal extremes) were related to whole-organism seasonal BMR change at the plot level (Table S5). In addition, whole-organism seasonal BMR change was related directly to the z-standardized LiDAR-derived structural-complexity index (Table S7), to explore whether forest structure was associated directly with seasonal BMR change. Because DTR was defined a priori as the primary measure of thermal variability, these analyses were considered exploratory.

## 3. Results

144 BMR observations from 137 unique individuals were obtained. Seven individuals were caught twice, hence measured twice, while all other individuals contributed a single observation. The measurements were distributed across 25 capture sessions across the five forest stands. The final dataset contained 68 blue tit measurements (41 autumn, 27 winter; 32 females, 36 males) and 76 great tit measurements (41 autumn, 35 winter; 41 females, 35 males). Post-respirometry body mass averaged 10.0 g in autumn and 9.78 g in winter for blue tits and 16.1 g in autumn and 15.8 g in winter for great tits. Mean whole-organism BMR was 0.767 mL min^-1^ in autumn and 0.766 mL min^-1^ in winter for blue tits, and 1.05 mL min^-1^ in autumn and 1.04 mL min^-1^ in winter for great tits.

### 3.1 Forest structural complexity and DTR

The microclimate dataset comprised 950 plot-day observations, corresponding to 190 days per forest (111 autumn and 79 winter days). Mean air temperature differed markedly between seasons, averaging 11.3°C in autumn and 5.4°C in winter across the five forests (Figure S2). In contrast, daily thermal range (DTR) differed relatively little between seasons, averaging 5.7°C in autumn and 6.0°C in winter. These seasonal differences in thermal conditions were consistent across the five forests (Figure S2). DTR differed consistently among forests, and plot rankings were strongly conserved between seasons (Pearson r = 0.948, P = 0.014; Spearman rho = 0.80; Table 2, Table S1). Forest structural complexity was negatively associated with DTR in both autumn (Pearson r = −0.766; Spearman rho = −0.80) and winter (Pearson r = −0.653; Spearman rho = −0.70), with a similar relationship for mean DTR across seasons (Pearson r = −0.722; Spearman rho = −0.70). Mean DTR tended to be narrower in structurally more complex forests (slope = −0.170, SE = 0.094, 95% CI: −0.469 to 0.129, R^2^ = 0.521, P = 0.169; Figure 1). The sign of this relationship did not change when individual forests were removed in turn (leave-one-plot-out slopes: −0.207 to −0.148).

**Figure 1.**
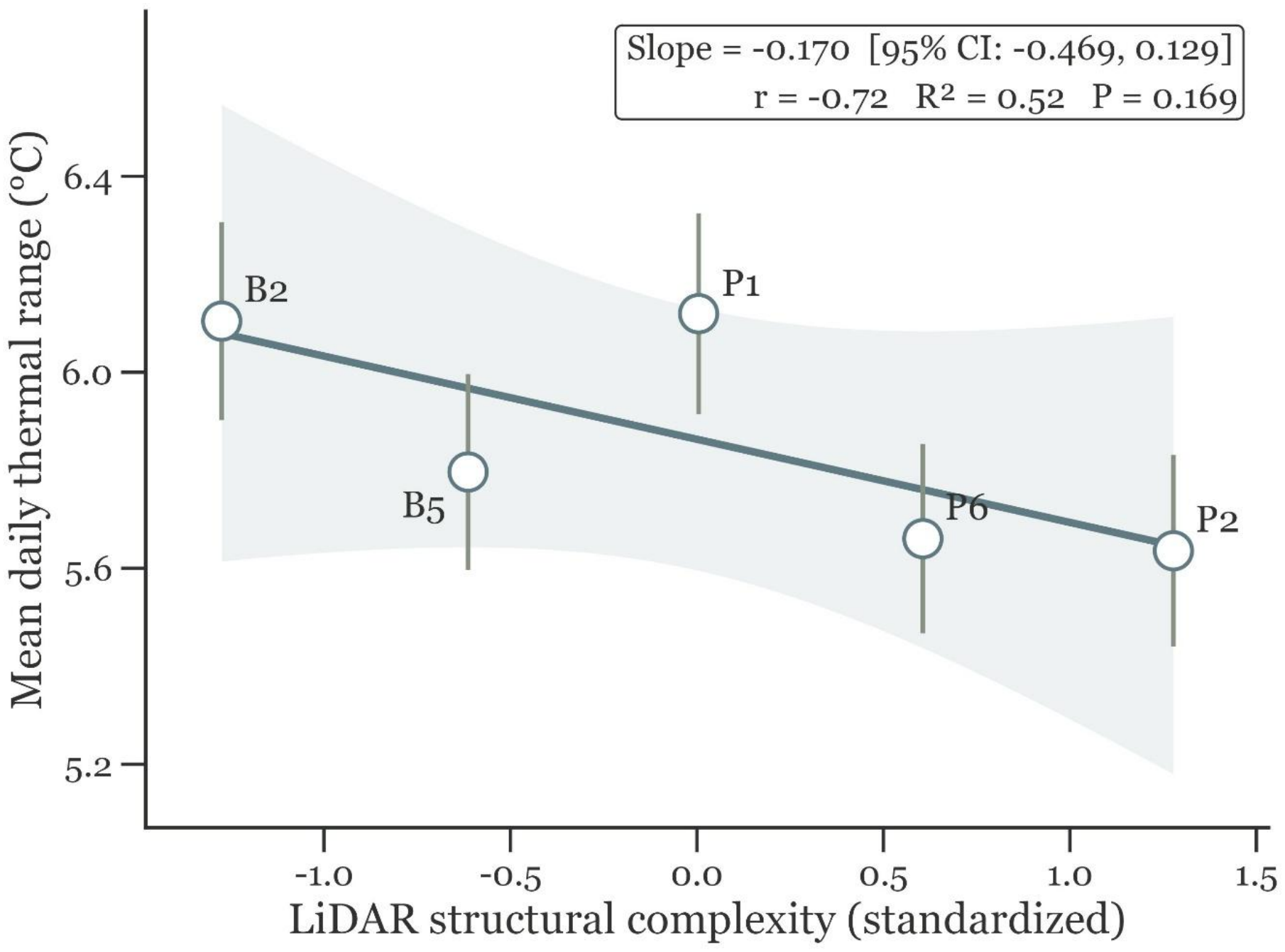
Relationship between standardized LiDAR-derived forest structural complexity and mean daily thermal range (DTR) across five forest plots. LiDAR structural complexity was standardized to a mean of zero and a standard deviation of one prior to analysis. Points represent individual forests and vertical error bars indicate the standard error of mean DTR. The regression line and shaded band show the fitted linear relationship and its 95% confidence interval. Mean DTR was calculated as the equal-weight mean of autumn and winter DTR.

**Table 2.** LiDAR-derived forest structural complexity and daily thermal range (DTR) in the five study forests. LiDAR values are shown on the original composite-index scale; a z-standardised version was used for the primary linear regression. Mean DTR represents the equal-weight mean of autumn and winter DTR.

| **Plot** | **Dominant tree** | **LiDAR structural-complexity index (original scale)** | **Autumn DTR (°C)** | **Winter DTR (°C)** | **Mean DTR (°C)** |
|---|---|---|---|---|---|
| B2 | Beech | -0.964 | 5.95 | 6.26 | 6.10 |
| B5 | Beech | -0.464 | 5.68 | 5.91 | 5.80 |
| P1 | Poplar | 0.003 | 5.94 | 6.29 | 6.12 |
| P6 | Poplar | 0.458 | 5.43 | 5.89 | 5.66 |
| P2 | Poplar | 0.967 | 5.47 | 5.81 | 5.64 |

### 3.2 Overall seasonal variation in BMR

There was no evidence of an overall seasonal difference in whole-organism BMR (season effect: estimate = −0.00008, P = 0.998), nor evidence that the seasonal response differed between species (Species × Season: estimate = −0.005, P = 0.886). The same pattern was found after accounting for body mass (Table S3). Post-respirometry body mass strongly predicted BMR (estimate = 1.136, P < 0.001), with no evidence that this allometric slope differed between species (Species × body mass: estimate = −0.004, P = 0.985; Table S3), and great tits had higher BMR than blue tits (estimate = 0.319, P < 0.001), whereas neither the overall winter effect (estimate = 0.034, SE = 0.023, P = 0.141) nor the Species × Season interaction showed clear evidence of an effect (estimate = −0.021, P = 0.446). These conclusions were unchanged when plot was included as a fixed effect or when sex and age were added as sensitivity covariates (Table S3).

### 3.3 Seasonal BMR change within forests

Despite the absence of an overall seasonal effect, plot-specific seasonal changes in whole-organism BMR ranged from −6.6% to +16.2% in blue tits and from −9.4% to +15.8% in great tits. Seasonal change differed among forests in blue tits (Plot × Season: F₄,₅₈ = 2.63, P = 0.043), but not in great tits (F₄,₁₁.₄₉ = 1.68, P = 0.221; Table S2; Figure 2). In blue tits, B5 was the only forest for which the whole-organism seasonal contrast excluded zero (+16.2%, 95% CI: +4.0 to +29.8%), whereas none of the great tit contrasts excluded zero. For mass-adjusted BMR, changes ranged from +0.2% to +7.6% in blue tits, with confidence intervals including zero at all five plots, and from −5.3% to +13.1% in great tits, where only P2 differed from zero (Table S2).

**Figure 2.**
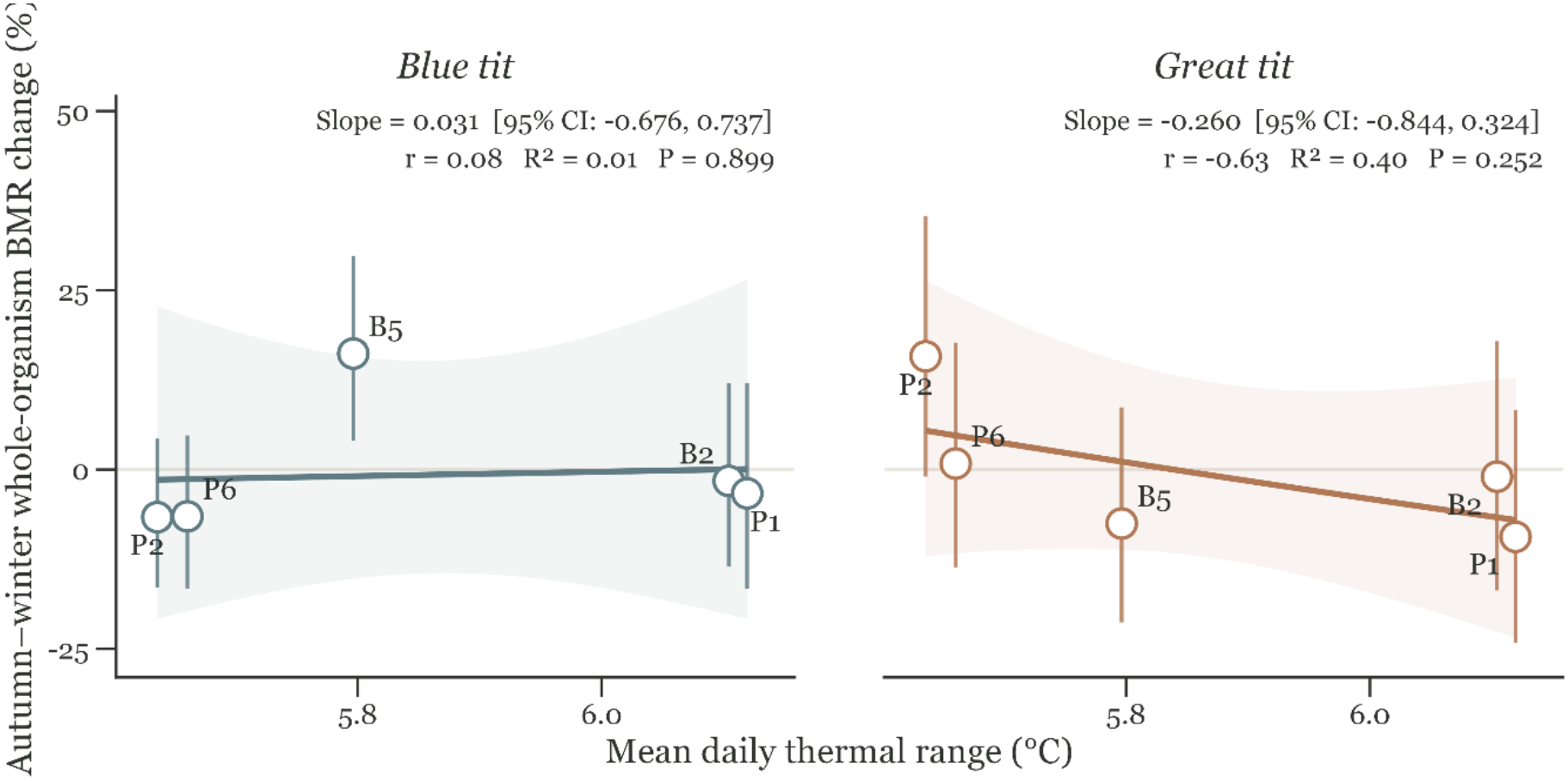
Relationship between mean daily thermal range (DTR) and seasonal whole-organism basal metabolic rate (BMR) change in blue tits and great tits. Points represent forest-specific autumn-to-winter changes in whole-organism BMR. Vertical error bars indicate 95% confidence intervals. Regression models were fitted to autumn-to-winter contrasts on the log BMR scale and back-transformed to percentage change for visualization.

### 3.4 Thermal variability and seasonal BMR change

Seasonal change in whole-organism BMR showed no clear positive relationship with mean DTR in either species, providing no evidence that greater daily thermal variability was associated with more positive autumn-to-winter BMR changes. No relationship was apparent in blue tits (slope = 0.031, SE = 0.222, 95% CI: −0.676 to 0.737, R² = 0.006, Pearson r = 0.080, P = 0.899; Spearman rho = 0.60, P = 0.350; Figure 2), corresponding to an estimated 1.5% change in the autumn-to-winter BMR ratio across the observed DTR gradient (0.48 °C; 3.1% per 1 °C). In great tits, the relationship was negative but uncertain (slope = −0.260, SE = 0.184, 95% CI: −0.844 to 0.324, R² = 0.401, Pearson r = −0.633, P = 0.252; Spearman rho = −0.90, P = 0.083; Figure 2), corresponding to an estimated 11.8% reduction across the observed DTR gradient (approximately 22.9% reduction per 1 °C). Inverse-variance weighting yielded the same qualitative result, with a near-zero positive slope in blue tits (0.062, 95% CI: −0.736 to 0.859, P = 0.822) and a negative slope in great tits (−0.263, 95% CI: −0.871 to 0.345, P = 0.262). Leave-one-plot-out analyses showed that the blue tit relationship was sensitive to individual forests (slopes: −0.068 to +0.110), whereas great tit slopes remained negative across all omissions (−0.380 to −0.089; Table S4).

### 3.5 Complementary and exploratory analyses

When BMR was adjusted for body mass, relationships between seasonal BMR change and DTR were negative but uncertain in both species (blue tits: slope = −0.073, SE = 0.057, 95% CI: −0.255 to 0.108, R² = 0.355, Pearson r = −0.596, P = 0.289; Spearman rho = −0.50, P = 0.450; great tits: slope = −0.266, SE = 0.116, 95% CI: −0.634 to 0.101, R² = 0.639, Pearson r = −0.800, P = 0.104; Spearman rho = −0.90, P = 0.083). This corresponded to estimated reductions in the autumn-to-winter BMR ratio of 3.5% and 12.1%, respectively, across the observed DTR gradient. The direction of these relationships was robust to inverse-variance weighting (blue tits: −0.069; great tits: −0.272) and to the sequential removal of individual forests (blue tits: −0.104 to −0.057; great tits: −0.304 to −0.166; Table S6). Seasonal changes in post-respirometry body mass were unrelated to DTR in either species (blue tits: r = 0.308, P = 0.614; great tits: r = −0.007, P = 0.991; Table S4). Adjusting for body mass therefore had little effect on the great tit slope, whereas in blue tits the slope changed from slightly positive for whole-organism BMR to slightly negative for mass-adjusted BMR. Exploratory analyses using alternative measures of thermal variability provided no clear evidence that seasonal change in whole-organism BMR increased with local thermal variability. In blue tits, seasonal BMR change tended to decline with both the autumn–winter mean-temperature contrast (slope = −0.855, 95% CI: −2.22 to 0.513, P = 0.141) and mean day-to-day temperature variability (slope = −2.17, 95% CI: −5.67 to 1.33, P = 0.143), whereas the relationship with thermal extreme span was weak (slope = 0.019, P = 0.765). No clear relationships were detected in great tits (all P ≥ 0.335; Table S5). Whole-organism seasonal BMR change was also unrelated to LiDAR-derived structural complexity in either species. The association was negative in blue tits (slope = −0.050, 95% CI: −0.189 to 0.089, P = 0.334) and positive but uncertain in great tits (slope = 0.063, 95% CI: −0.071 to 0.197, P = 0.231; Table S7). Given the negative correlation between LiDAR-derived structural complexity and mean DTR (r = −0.72), this exploratory analysis is not independent of the DTR analysis.

## 4. Discussion

This study examined whether forest structural complexity modifies local thermal variability and whether these fine-scale microclimatic differences are associated with seasonal metabolic flexibility in blue tits and great tits. Two main findings emerged. First, structurally more complex forests tended to experience narrower daily thermal ranges. Second, we found no clear evidence that signed seasonal changes in whole-organism BMR were associated with DTR in either species.

The tendency for structurally more complex forests to exhibit narrower DTR is consistent with the established capacity of forest canopies and structurally complex stands to buffer near-ground temperatures (Greiser et al., 2024; Terschanski et al., 2024; Mwamulima et al., 2025; Gril et al., 2026). Canopy cover can reduce incoming solar radiation and daytime heating, while vegetation structure alters long-wave radiation, turbulent exchange, wind penetration and evapotranspiration, collectively decoupling understory conditions from the free atmosphere (De Frenne et al., 2019, 2021; Zellweger et al., 2019). Particularly relevant to the present study, Ehbrecht et al. (2019) showed directly that increasing structural heterogeneity in temperate forests reduced diurnal temperature range, providing a close mechanistic parallel to the negative LiDAR complexity-DTR relationship observed here. Nevertheless, the thermal contrast among the five forests was relatively small. Mean DTR varied by only 0.48 °C between the lowest- and highest-DTR sites. The result therefore reflects subtle microclimatic differentiation rather than sharply contrasting thermal environments. The strong correspondence between autumn and winter DTR rankings is important in this respect, because it suggests that these relatively small differences represented persistent properties of the forests rather than short-lived seasonal anomalies. Such fine-scale buffering may still be ecologically relevant, since forest microclimates can differ substantially from regional climate and can modify the thermal exposure experienced by organisms even over short distances (De Frenne et al., 2021; Scheffers et al., 2014).

Neither whole-organism nor mass-adjusted BMR differed between autumn and winter, and seasonal BMR change showed no positive relationship with DTR in either species. Our results provided no clear evidence that daily thermal variability predicted signed seasonal changes in BMR across forests. However, because the CVH concerns the extent of physiological flexibility rather than necessarily its direction, analyses of signed seasonal contrasts do not capture all possible expressions of this hypothesis. Seasonal changes in BMR vary considerably in magnitude and direction among species, populations and climatic contexts (McKechnie, 2008; Swanson, 2010; Swanson & Vézina, 2015; Pacioni et al., 2023, 2024), and previous studies supporting the CVH compared populations or habitats that differed far more in thermal regime than the forests studied here. Rufous-collared sparrows from more seasonal environments showed greater BMR responses to thermal acclimation (Cavieres & Sabat, 2008), dark-eyed junco populations from more thermally heterogeneous environments showed greater flexibility in thermogenic capacity (Stager et al., 2021), and horned larks occupying exposed habitats showed greater seasonal metabolic flexibility than house sparrows in sheltered habitats (Oboikovitz & Swanson, 2022), although the latter comparison also confounded habitat and species. By contrast, mean DTR differed only subtly among our forests. The CVH was formulated to explain differences among populations experiencing substantially different climatic regimes, and the microclimatic differences generated by forest structure within a single regional climate may be too small to produce differences in seasonal BMR adjustment. Birds may also buffer local thermal differences behaviorally, by selecting favorable microhabitats and roost sites (Scheffers et al., 2014; Oboikovitz & Swanson, 2022), or through traits other than BMR, such as summit metabolic rate and cold tolerance (Liknes & Swanson, 2011; Swanson & Vézina, 2015). Indeed, a recent study on free-living blue tits found that BMR and summit metabolic rate were not significantly correlated after accounting for body mass (Engert et al., 2026), suggesting that variation in maintenance metabolism does not necessarily reflect variation in thermogenic capacity.

Several limitations should be considered. Although the relatively large number of birds improved the precision of the seasonal BMR estimates within each forest, replication of the LiDAR and microclimate gradients was limited to five forests, which contributed to the broad confidence intervals around the estimated relationships. Dominant tree type also partly covaried with structural complexity, as the two beech-dominated forests had lower complexity scores than the three poplar-dominated forests, so the effects of stand composition and structural complexity could not be separated; the relationship between structural complexity and DTR should therefore be interpreted as an association along the sampled forest-structure gradient. Forest structure was characterized from a single UAV-LiDAR survey conducted under leaf-off conditions, while leaf-on and leaf-off acquisitions can differ in derived structural metrics (Davison et al., 2020; Zhu et al., 2020). Thermal exposure was represented by ambient air temperature from two stations per forest, which does not integrate radiation and convection as directly as operative temperature (Bakken, 1992; Dzialowski, 2005), particularly for mobile birds that can select among canopy layers, sheltered vegetation, cavities and roost sites. The seasonal comparison covered autumn and winter rather than the full annual thermal cycle and may therefore capture only part of annual metabolic flexibility (McKechnie, 2008; Swanson, 2010; Swanson & Vézina, 2015). Finally, only seven individuals were sampled in both seasons, so seasonal BMR changes represent population-level responses. Although blue tits and great tits are predominantly resident or partially migratory in western Europe (Smallegange et al., 2010), with resident populations documented in Belgium (van Iersel et al., 2023), dispersal and local movements among woodland fragments occur in both species (Matthysen et al., 2001, 2010), and some turnover between the autumn and winter samples cannot be excluded.

In conclusion, structurally more complex forests tended to have narrower daily thermal ranges, but the resulting microclimatic differences were small, and seasonal adjustment of BMR did not track them in either species. Because both species were sampled across the same forest gradient, this study provides a within-species test of the CVH at a spatial scale at which it has rarely been examined. Our results suggest that the relatively small differences in daily thermal variability among forests within a single regional climate were not associated with detectable differences in signed seasonal BMR responses. Testing the CVH at fine spatial scales will require broader thermal contrasts, more replicate forests, measurements of operative temperature and repeated measurements of individuals, and should include traits such as summit metabolic rate that may respond more strongly than BMR.

## Acknowledgements

The authors would like to thank Patrick De Backer, Seppe Deprez, Hans Matheve, Marina Sentís and Alizée Vernouillet for their valuable assistance during fieldwork.

## Author contributions

Conceptualization: C.P., W.M., D.S., L.L., F.V.; Methodology: C.P.; Fieldwork and data collection: C.P., L.D., R.X., P.D.B.; UAV LiDAR data acquisition: C.P., L.C., W.M.; Data curation: C.P., L.D., R.X., P.D.B.; Data analysis: C.P., L.D.; Visualization: C.P., L.D.; Supervision: D.S., F.V., L.L.; Project administration: L.L., F.V.; Funding acquisition: L.L.; Writing – original draft: C.P.; Writing – review & editing: all authors.

## Data availability

The data and the R script supporting the findings of this study will be made publicly available in an open-access repository upon publication.

## References

Axelsson, P. (2000). DEM generation from laser scanner data using adaptive TIN models. International Archives of Photogrammetry and Remote Sensing, 33(B4), 110–117.

Bakken, G. S. (1992). Measurement and Application of Operative and Standard Operative Temperatures in Ecology. American Zoologist, 32(2), 194–216. 10.1093/icb/32.2.194

Bates, D., Mächler, M., Bolker, B., & Walker, S. (2015). Fitting Linear Mixed-Effects Models Using lme4. Journal of Statistical Software, 67, 1–48. 10.18637/jss.v067.i01

Bouvier, M., Durrieu, S., Fournier, R. A., & Renaud, J.-P. (2015). Generalizing predictive models of forest inventory attributes using an area-based approach with airborne laser scanning data. Remote Sensing of Environment, 156, 322–334. 10.1016/j.rse.2014.10.004.

Broggi, J., Hohtola, E., Koivula, K., Orell, M., Thomson, R. L., & Nilsson, J.-Å. (2007). Sources of variation in winter basal metabolic rate in the great tit. Functional Ecology, 21(3), 528–533. 10.1111/j.1365-2435.2007.01255.x

Bushuev, A., Zubkova, E., Tolstenkov, O., & Kerimov, A. (2021). Basal metabolic rate in free-ranging tropical birds lacks long-term repeatability and is influenced by ambient temperature. Journal of Experimental Zoology Part A: Ecological and Integrative Physiology, 335(8), 668–677. 10.1002/jez.2532

Bushuev, A. V., Tolstenkov, O. O., Palko, I. V., Pacioni, C., Strubbe, D., Lens, L., … & Kerimov, A. B. (2025). Migratory birds on wintering grounds in tropics have a higher basal metabolic rate than tropical residents. Ecological and Evolutionary Physiology, 98(5), 315–335. 10.1086/737777

Catfolis, B., Vanroy, T., Verheyen, K., Baeten, L., Martel, A., Pasmans, F., Strubbe, D., & Lens, L. (2023). Avian nutritional condition increases with forest structural complexity. Ecological Indicators, 154, 110536. 10.1016/j.ecolind.2023.110536

Cavieres, G., & Sabat, P. (2008). Geographic variation in the response to thermal acclimation in rufous-collared sparrows: Are physiological flexibility and environmental heterogeneity correlated? Functional Ecology, 22(3), 509–515. 10.1111/j.1365-2435.2008.01382.x

Davison, S., Donoghue, D. N. M., & Galiatsatos, N. (2020). The effect of leaf-on and leaf-off forest canopy conditions on LiDAR derived estimations of forest structural diversity. International Journal of Applied Earth Observation and Geoinformation, 92, 102160. 10.1016/j.jag.2020.102160

De Frenne, P., Beugnon, R., Klinges, D., Lenoir, J., Niittynen, P., Pincebourde, S., Senior, R. A., Aalto, J., Chytrý, K., Gillingham, P. K., Greiser, C., Gril, E., Haesen, S., Kearney, M., Kopecký, M., le Roux, P. C., Luoto, M., Maclean, I., Man, M., … Van Meerbeek, K. (2025). Ten practical guidelines for microclimate research in terrestrial ecosystems. Methods in Ecology and Evolution, 16(2), 269–294. 10.1111/2041-210X.14476

De Frenne, P., Lenoir, J., Luoto, M., Scheffers, B. R., Zellweger, F., Aalto, J., Ashcroft, M. B., Christiansen, D. M., Decocq, G., De Pauw, K., Govaert, S., Greiser, C., Gril, E., Hampe, A., Jucker, T., Klinges, D. H., Koelemeijer, I. A., Lembrechts, J. J., Marrec, R., … Hylander, K. (2021). Forest microclimates and climate change: Importance, drivers and future research agenda. Global Change Biology, 27(11), 2279–2297. 10.1111/gcb.15569

De Frenne, P., Zellweger, F., Rodríguez-Sánchez, F., Scheffers, B. R., Hylander, K., Luoto, M., Vellend, M., Verheyen, K., & Lenoir, J. (2019). Global buffering of temperatures under forest canopies. Nature Ecology & Evolution, 3(5), 744–749. 10.1038/s41559-019-0842-1

Dzialowski, E. M. (2005). Use of operative temperature and standard operative temperature models in thermal biology. Journal of Thermal Biology, 30(4), 317–334. 10.1016/j.jtherbio.2005.01.005

Ehbrecht, M., Schall, P., Ammer, C., Fischer, M., & Seidel, D. (2019). Effects of structural heterogeneity on the diurnal temperature range in temperate forest ecosystems. Forest Ecology and Management, 432, 860–867. 10.1016/j.foreco.2018.10.008

Eichhorn, G., Enstipp, M. R., Georges, J.-Y., Hasselquist, D., & Nolet, B. A. (2019). Resting metabolic rate in migratory and non-migratory geese following range expansion: Go south, go low. Oikos, 128(10), 1424–1434. 10.1111/oik.06468

Engert, E. R., Grange, M., Nord, A., Andreasson, F., & Nilsson, J. Å. (2026). Fitness and flexibility of metabolic phenotypes in a temperate resident bird. Functional Ecology. 10.1111/1365-2435.70459)

Gaston, K. J., & Chown, S. L. (1999). Elevation and Climatic Tolerance: A Test Using Dung Beetles. Oikos, 86(3), 584–590. 10.2307/3546663

Gavrilov, V. M., & Dolnik, V. R. (1985). Basal metabolic rate, thermoregulation and existence energy in birds: World data. Acta XVIII Congressus Internationalis Ornithologici, 1, 421–466.

González-Medina, E., Playà-Montmany, N., Cabello-Vergel, J., Parejo, M., Abad-Gómez, J. M., Sánchez-Guzmán, J. M., Villegas, A., Gutiérrez, J. S., & Masero, J. A. (2023). Mediterranean songbirds show pronounced seasonal variation in thermoregulatory traits. Comparative Biochemistry and Physiology Part A: Molecular & Integrative Physiology, 280, 111408. 10.1016/j.cbpa.2023.111408

Greiser, C., Hederová, L., Vico, G., Wild, J., Macek, M., & Kopecký, M. (2024). Higher soil moisture increases microclimate temperature buffering in temperate broadleaf forests. Agricultural and Forest Meteorology, 345, 109828. 10.1016/j.agrformet.2023.109828

Gril, E., Terschanski, J., Spicher, F., Bonigen, J., Havet, N., & Lenoir, J. (2026). Terrestrial lidar *versus* field surveys to assess microclimate temperature buffering in forests. Forest Ecology and Management, 615, 123837. 10.1016/j.foreco.2026.123837

Jenness, J. S. (2004). Calculating landscape surface area from digital elevation models. Wildlife Society Bulletin, 32(3), 829–839.

Kemppinen, J., Lembrechts, J. J., Van Meerbeek, K., Carnicer, J., Chardon, N. I., Kardol, P., Lenoir, J., Liu, D., Maclean, I., Pergl, J., Saccone, P., Senior, R. A., Shen, T., Słowińska, S., Vandvik, V., von Oppen, J., Aalto, J., Ayalew, B., Bates, O., … De Frenne, P. (2024). Microclimate, an important part of ecology and biogeography. Global Ecology and Biogeography, 33(6), e13834. 10.1111/geb.13834

Khosravipour, A., Skidmore, A. K., Isenburg, M., Wang, T., & Hussin, Y. A. (2014). Generating pit-free canopy height models from airborne lidar. Photogrammetric Engineering & Remote Sensing, 80(9), 863–872.

Kuznetsova, A., Brockhoff, P. B., & Christensen, R. H. B. (2017). lmerTest Package: Tests in Linear Mixed Effects Models. Journal of Statistical Software, 82, 1–26. 10.18637/jss.v082.i13

Lenth, R. V., Bolker, B., Buerkner, P., Giné-Vázquez, I., Herve, M., Jung, M., Love, J., Miguez, F., Riebl, H., & Singmann, H. (2023). emmeans: Estimated Marginal Means, aka Least-Squares Means (Version 1.8.8) [Computer software]. https://cran.r-project.org/web/packages/emmeans/index.html

Lighton, J. R. B. (2018). Measuring Metabolic Rates: A Manual for Scientists (2nd ed.). Oxford University Press. 10.1093/oso/9780198830399.001.0001

Liknes, E. T., Scott, S. M., & Swanson, D. L. (2002). Seasonal Acclimatization in the American Goldfinch Revisited: To What Extent do Metabolic Rates Vary Seasonally? The Condor: Ornithological Applications, 104(3), 548–557. 10.1093/condor/104.3.548

Liknes, E. T., & Swanson, D. L. (2011). Phenotypic flexibility of body composition associated with seasonal acclimatization in passerine birds. Journal of Thermal Biology, 36(6), 363–370. 10.1016/j.jtherbio.2011.06.010

Maclean, I. M. D., Duffy, J. P., Haesen, S., Govaert, S., De Frenne, P., Vanneste, T., Lenoir, J., Lembrechts, J. J., Rhodes, M. W., & Van Meerbeek, K. (2021). On the measurement of microclimate. Methods in Ecology and Evolution, 12(8), 1397–1410. 10.1111/2041-210X.13627

Matthysen, E., Adriaensen, F., & Dhondt, A. (2001). Local recruitment of Great and Blue Tits (Parus major, P. caeruleus) in relation to study plot size and degree of isolation. Ecography, 24, 33–42. 10.1034/j.1600-0587.2001.240105.x

Matthysen, E., Van Overveld, T., Van de Casteele, T., & Adriaensen, F. (2010). Family movements before independence influence natal dispersal in a territorial songbird. Oecologia, 162(3), 591–597. 10.1007/s00442-009-1483-x

McKechnie, A. E. (2008). Phenotypic flexibility in basal metabolic rate and the changing view of avian physiological diversity: A review. Journal of Comparative Physiology B, 178(3), 235–247. 10.1007/s00360-007-0218-8

McNab, B. K. (1997). On the Utility of Uniformity in the Definition of Basal Rate of Metabolism. Physiological Zoology, 70(6), 718–720. 10.1086/515881

McNab, B. K. (2002). The Physiological Ecology of Vertebrates: A View from Energetics. Cornell University Press.

Muñoz-Sabater, J., Dutra, E., Agustí-Panareda, A., Albergel, C., Arduini, G., Balsamo, G., … & Thépaut, J. N. (2021). ERA5-Land: A state-of-the-art global reanalysis dataset for land applications. Earth system science data discussions, 2021, 1–50. 10.5194/essd-13-4349-2021

Mwamulima, T., Bennett, L. T., Lane, P. N. J., & Sheridan, G. J. (2025). Quantifying forest structure effects on microclimate buffering across a climatic gradient in temperate Australia. Forest Ecology and Management, 586, 122686. 10.1016/j.foreco.2025.122686

Oboikovitz, P., & Swanson, D. L. (2022). Seasonal metabolic flexibility is correlated with microclimate variation in horned larks and house sparrows. Current Zoology, 68(2), 199–210. 10.1093/cz/zoab037

Pacioni, C., Bushuev, A., Sentís, M., Kerimov, A., Ivankina, E., Lens, L., & Strubbe, D. (2024). Metabolic adjustments to winter severity in two geographically separated great tit (Parus major) populations. Journal of Experimental Zoology Part A: Ecological and Integrative Physiology, 341(4), 410–420. 10.1002/jez.2790

Pacioni, C., Sentís, M., Hambly, C., Speakman, J. R., Kerimov, A., Bushuev, A., Lens, L., & Strubbe, D. (2023). Great tits (Parus major) in a west European temperate forest show little seasonal variation in metabolic energy requirements. Journal of Thermal Biology, 118, 103748. 10.1016/j.jtherbio.2023.103748

Piersma, T., & Drent, J. (2003). Phenotypic flexibility and the evolution of organismal design. Trends in Ecology & Evolution, 18(5), 228–233. 10.1016/S0169-5347(03)00036-3

Royal Meteorological Institute of Belgium (KMI). (2026). Climate Atlas of Belgium: Climate normals 1991–2020.

Roussel, J.-R., Auty, D., Coops, N. C., Tompalski, P., Goodbody, T. R. H., Sánchez Meador, A., Bourdon, J.-F., de Boissieu, F., & Achim, A. (2020). lidR: An R package for analysis of Airborne Laser Scanning data. Remote Sensing of Environment, 251, 112061. 10.1016/j.rse.2020.112061.

Scheffers, B. R., Edwards, D. P., Diesmos, A., Williams, S. E., & Evans, T. A. (2014). Microhabitats reduce animal’s exposure to climate extremes. Global Change Biology, 20(2), 495–503. 10.1111/gcb.12439

Smallegange, I. M., Fiedler, W., Köppen, U., Geiter, O., & Bairlein, F. (2010). Tits on the move: Exploring the impact of environmental change on blue tit and great tit migration distance. Journal of Animal Ecology, 79(2), 350–357. 10.1111/j.1365-2656.2009.01643.x

Smit, B., & McKechnie, A. E. (2010). Avian seasonal metabolic variation in a subtropical desert: Basal metabolic rates are lower in winter than in summer. Functional Ecology, 24(2), 330–339. 10.1111/j.1365-2435.2009.01646.x

Stager, M., Senner, N. R., Swanson, D. L., Carling, M. D., Eddy, D. K., Greives, T. J., & Cheviron, Z. A. (2021). Temperature heterogeneity correlates with intraspecific variation in physiological flexibility in a small endotherm. Nature Communications, 12(1), 4401. 10.1038/s41467-021-24588-6

Swanson, D. L. (2010). Seasonal Metabolic Variation in Birds: Functional and Mechanistic Correlates. In C. F. Thompson (Ed.), Current Ornithology Volume 17 (pp. 75–129). Springer. 10.1007/978-1-4419-6421-2_3

Swanson, D. L., Stager, M., Vézina, F., Liu, J.-S., McKechnie, A. E., & Amirkhiz, R. G. (2023). Evidence for a maintenance cost for birds maintaining highly flexible basal, but not summit, metabolic rates. Scientific Reports, 13(1), 8968. 10.1038/s41598-023-36218-w

Swanson, D. L., & Vézina, F. (2015). Environmental, ecological and mechanistic drivers of avian seasonal metabolic flexibility in response to cold winters. Journal of Ornithology, 156(1), 377–388. 10.1007/s10336-015-1192-7

Terschanski, J., Nunes, M. H., Aalto, I., Pellikka, P., Wekesa, C., & Maeda, E. E. (2024). The role of vegetation structural diversity in regulating the microclimate of human-modified tropical ecosystems. Journal of Environmental Management, 360, 121128. 10.1016/j.jenvman.2024.121128

van Iersel, R., Boiten, G., Pinxten, R., & Eens, M. (2023). Untangling behaviours: Independent expressions of female–female aggression and snake-like hissing in the blue tit (Cyanistes caeruleus). Scientific Reports, 13(1), 16346. 10.1038/s41598-023-43652-3

Wei, L., Sanczuk, P., Vangansbeke, P., De Pauw, K., Vanneste, T., Bollmann, K., Brunet, J., Calders, K., Cousins, S. A. O., Diekmann, M., Gasperini, C., Graae, B. J., Hedwall, P.-O., Iacopetti, G., Lenoir, J., Orczewska, A., Ponette, Q., Plue, J., Santi, I., … De Frenne, P. (2025). Interactive Effects of Weather and Forest Structure on Microclimate Buffering in European Deciduous Forests. Global Change Biology, 31(12), e70634. 10.1111/gcb.70634

Wickham, H., Averick, M., Bryan, J., Chang, W., McGowan, L. D., François, R., Grolemund, G., Hayes, A., Henry, L., Hester, J., Kuhn, M., Pedersen, T. L., Miller, E., Bache, S. M., Müller, K., Ooms, J., Robinson, D., Seidel, D. P., Spinu, V., … Yutani, H. (2019). Welcome to the Tidyverse. Journal of Open Source Software, 4(43), 1686. 10.21105/joss.01686

Zellweger, F., Coomes, D., Lenoir, J., Depauw, L., Maes, S. L., Wulf, M., Kirby, K. J., Brunet, J., Kopecký, M., Máliš, F., Schmidt, W., Heinrichs, S., den Ouden, J., Jaroszewicz, B., Buyse, G., Spicher, F., Verheyen, K., & De Frenne, P. (2019). Seasonal drivers of understorey temperature buffering in temperate deciduous forests across Europe. Global Ecology and Biogeography, 28(12), 1774–1786. 10.1111/geb.12991

Zhu, X., Liu, J., Skidmore, A. K., Premier, J., & Heurich, M. (2020). A voxel matching method for effective leaf area index estimation in temperate deciduous forests from leaf-on and leaf-off airborne LiDAR data. Remote Sensing of Environment, 240, 111696. 10.1016/j.rse.2020.111696

Zuur, A. F., Ieno, E. N., & Elphick, C. S. (2010). A protocol for data exploration to avoid common statistical problems. Methods in Ecology and Evolution, 1(1), 3–14. 10.1111/j.2041-210X.2009.00001.x

