## Supplemental Data 1 for "A fine-scale test of the climatic variability hypothesis in blue tits (*Cyanistes caeruleus*) and great tits (*Parus major*)"

### Supplementary material

Table S1. Forest structural complexity and thermal variability.

| Plot | SCI (original scale) | SCI (z-standardised) | Autumn DTR (°C) | Winter DTR (°C) | Mean DTR (°C) |
| --- | ---: | ---: | ---: | ---: | ---: |
| B2 | -0.964000 | -1.274275 | 5.948 | 6.260 | 6.104 |
| B5 | -0.464315 | -0.613760 | 5.678 | 5.914 | 5.796 |
| P6 | 0.458348 | 0.605873 | 5.431 | 5.890 | 5.660 |
| P1 | 0.003404 | 0.004500 | 5.944 | 6.294 | 6.119 |
| P2 | 0.966561 | 1.277662 | 5.465 | 5.806 | 5.636 |

Table S2. Plot-specific seasonal changes in whole-organism and mass-adjusted BMR.

| Species | Plot | n autumn | n winter | Whole-organism BMR change (%) | 95% CI | p | Mass-adjusted BMR change (%) | 95% CI | p |
| --- | --- | --- | --- | --- | --- | --- | --- | --- | --- |
| BT | B2 | 6 | 5 | -1.6 | -13.5 to 12.0 | 0.807 | 0.2 | -8.9 to 10.2 | 0.970 |
| BT | B5 | 8 | 7 | 16.2 | 4.0 to 29.8 | 0.009 | 7.6 | -1.1 to 17.0 | 0.088 |
| BT | P1 | 7 | 3 | -3.3 | -16.6 to 12.1 | 0.649 | 0.3 | -10.1 to 11.9 | 0.954 |
| BT | P2 | 8 | 7 | -6.6 | -16.4 to 4.3 | 0.220 | 2.8 | -5.7 to 12.0 | 0.525 |
| BT | P6 | 12 | 5 | -6.5 | -16.6 to 4.8 | 0.241 | 3.2 | -5.5 to 12.7 | 0.482 |
| GT | B2 | 7 | 7 | -1.0 | -16.9 to 17.9 | 0.903 | -3.8 | -15.9 to 10.1 | 0.542 |
| GT | B5 | 10 | 7 | -7.5 | -21.3 to 8.7 | 0.310 | -4.7 | -15.9 to 7.9 | 0.410 |
| GT | P1 | 6 | 6 | -9.4 | -24.2 to 8.3 | 0.254 | -5.3 | -17.5 to 8.7 | 0.408 |
| GT | P2 | 8 | 7 | 15.8 | -1.0 to 35.4 | 0.064 | 13.1 | 0.2 to 27.6 | 0.046 |
| GT | P6 | 10 | 8 | 0.8 | -13.6 to 17.7 | 0.908 | 5.5 | -6.4 to 18.9 | 0.345 |

Table S3. Body-mass adjustment and sensitivity analyses of seasonal BMR models.

| Analysis | Term | Estimate | SE | 95% CI low | 95% CI high | p |
| --- | --- | --- | --- | --- | --- | --- |
| Body-mass slope validation | log_BM_after_c_species | 1.131 | 0.103 | 0.927 | 1.335 | <0.001 |
| Body-mass slope validation | SpeciesGT | 0.308 | 0.014 | 0.281 | 0.336 | <0.001 |
| Body-mass slope validation | SeasonWinter | 0.022 | 0.016 | -0.011 | 0.055 | 0.172 |
| Body-mass slope validation | log_BM_after_c_species | 1.133 | 0.139 | 0.857 | 1.408 | <0.001 |
| Body-mass slope validation | SpeciesGT | 0.308 | 0.014 | 0.281 | 0.336 | <0.001 |
| Body-mass slope validation | SeasonWinter | 0.022 | 0.016 | -0.011 | 0.055 | 0.172 |
| Body-mass slope validation | log_BM_after_c_species:SpeciesGT | -0.004 | 0.205 | -0.409 | 0.402 | 0.985 |
| Pooled mass-adjusted seasonal model | log_BM_after_c_species | 1.136 | 0.105 | 0.929 | 1.343 | <0.001 |
| Pooled mass-adjusted seasonal model | SpeciesGT | 0.319 | 0.019 | 0.282 | 0.355 | <0.001 |
| Pooled mass-adjusted seasonal model | SeasonWinter | 0.034 | 0.023 | -0.012 | 0.080 | 0.141 |
| Pooled mass-adjusted seasonal model | SpeciesGT:SeasonWinter | -0.021 | 0.028 | -0.077 | 0.034 | 0.446 |
| Mass-adjusted model + plot | log_BM_after_c_species | 1.152 | 0.106 | 0.943 | 1.361 | <0.001 |
| Mass-adjusted model + plot | SpeciesGT | 0.320 | 0.019 | 0.284 | 0.357 | <0.001 |
| Mass-adjusted model + plot | SeasonWinter | 0.037 | 0.024 | -0.012 | 0.085 | 0.135 |
| Mass-adjusted model + plot | PlotP6 | 0.003 | 0.028 | -0.058 | 0.064 | 0.914 |
| Mass-adjusted model + plot | PlotP1 | 0.011 | 0.031 | -0.057 | 0.078 | 0.733 |
| Mass-adjusted model + plot | PlotB5 | 0.012 | 0.029 | -0.051 | 0.074 | 0.691 |
| Mass-adjusted model + plot | PlotP2 | -0.027 | 0.029 | -0.089 | 0.036 | 0.370 |
| Mass-adjusted model + plot | SpeciesGT:SeasonWinter | -0.024 | 0.028 | -0.080 | 0.032 | 0.395 |
| Mass-adjusted model + plot + sex/age | log_BM_after_c_species | 1.289 | 0.136 | 1.020 | 1.557 | <0.001 |
| Mass-adjusted model + plot + sex/age | SpeciesGT | 0.318 | 0.019 | 0.281 | 0.355 | <0.001 |
| Mass-adjusted model + plot + sex/age | SeasonWinter | 0.032 | 0.023 | -0.016 | 0.080 | 0.182 |

| | | | | | | |
|---|---|---|---|---|---|---|
| Mass-adjusted model + plot + sex/age | PlotP6 | 0.003 | 0.027 | -0.056 | 0.062 | 0.907 |
| Mass-adjusted model + plot + sex/age | PlotP1 | 0.008 | 0.030 | -0.057 | 0.073 | 0.788 |
| Mass-adjusted model + plot + sex/age | PlotB5 | 0.010 | 0.028 | -0.050 | 0.070 | 0.732 |
| Mass-adjusted model + plot + sex/age | PlotP2 | -0.019 | 0.028 | -0.079 | 0.042 | 0.519 |
| Mass-adjusted model + plot + sex/age | SexM | -0.031 | 0.018 | -0.068 | 0.005 | 0.091 |
| Mass-adjusted model + plot + sex/age | AgeJuvenile | -0.086 | 0.061 | -0.207 | 0.035 | 0.161 |
| Mass-adjusted model + plot + sex/age | SpeciesGT:SeasonWinter | -0.025 | 0.028 | -0.081 | 0.031 | 0.377 |

Table S4. Seasonal change in whole-organism BMR in relation to daily thermal range, with complementary seasonal body-mass analyses.

| Analysis | Species | n | Slope | SE | 95% CI | P | $R^2$ | Pearson r | Pearson P | Spearman ρ | Spearman P | Weighted slope | Weighted 95% CI | Weighted P | LOO slope range |
|---|---|---|---|---|---|---|---|---|---|---|---|---|---|---|---|
| Whole-organism BMR seasonal change | BT | 5 | 0.031 | 0.222 | −0.676 to 0.737 | 0.899 | 0.006 | 0.080 | 0.899 | 0.600 | 0.350 | 0.062 | −0.736 to 0.859 | 0.822 | −0.068 to 0.110 |
| Whole-organism BMR seasonal change | GT | 5 | −0.260 | 0.184 | −0.844 to 0.324 | 0.252 | 0.401 | −0.633 | 0.252 | −0.900 | 0.083 | −0.263 | −0.871 to 0.345 | 0.262 | −0.380 to −0.089 |
| Post-respirometry body-mass seasonal change | BT | 5 | 8.463 | 15.103 | −39.601 to 56.528 | 0.614 | 0.095 | 0.308 | 0.614 | 0.500 | 0.450 | — | — | — | — |
| Post-respirometry body-mass seasonal change | GT | 5 | −0.106 | 8.651 | −27.637 to 27.424 | 0.991 | <0.001 | −0.007 | 0.991 | −0.300 | 0.683 | — | — | — | — |

**Note.** Slopes for whole-organism BMR represent the relationship between mean daily thermal range and log-transformed winter-to-autumn BMR change. Primary estimates are based on unweighted regressions across the five forests. Inverse-variance-weighted estimates and leave-one-plot-out (LOO) slope ranges are shown as sensitivity analyses for whole-organism BMR. Body-mass analyses are complementary.

Table S5. Relationships between secondary measures of thermal variability and seasonal change in whole-organism BMR.

| Species | Metric | n | Slope | SE | 95% CI low | 95% CI high | P | R2 | Pearson r | Pearson P | Spearman rho | Spearman P | Weighted slope | Weighted CI low | Weighted CI high | Weighted P |
| --- | --- | --- | --- | --- | --- | --- | --- | --- | --- | --- | --- | --- | --- | --- | --- | --- |
| BT | Autumn-winter mean-temperature contrast | 5 | -0.854 | 0.429 | -2.221 | 0.512 | 0.141 | 0.568 | -0.754 | 0.141 | -0.4 | 0.517 | -0.862 | -2.256 | 0.5306126 | 0.143 |
| BT | Day-to-day SD of daily mean temperature | 5 | -2.168 | 1.099 | -5.667 | 1.330 | 0.143 | 0.564 | -0.751 | 0.143 | -0.1 | 0.950 | -2.339 | -5.855 | 1.1761963 | 0.124 |
| BT | Total thermal extreme span | 5 | 0.019 | 0.058 | -0.166 | 0.204 | 0.765 | 0.034 | 0.185 | 0.765 | -0.1 | 0.950 | 0.017 | -0.180 | 0.2149843 | 0.797 |
| GT | Autumn-winter mean-temperature contrast | 5 | 0.049 | 0.696 | -2.165 | 2.265 | 0.947 | 0.001 | 0.041 | 0.947 | 0.0 | 1.000 | 0.069 | -2.066 | 2.2060202 | 0.924 |
| GT | Day-to-day SD of daily mean temperature | 5 | 0.354 | 1.762 | -5.255 | 5.963 | 0.854 | 0.013 | 0.115 | 0.854 | 0.1 | 0.950 | 0.428 | -5.188 | 6.0468589 | 0.824 |
| GT | Total thermal extreme span | 5 | 0.060 | 0.052 | -0.107 | 0.228 | 0.335 | 0.304 | 0.551 | 0.335 | 0.4 | 0.517 | 0.057 | -0.111 | 0.2256831 | 0.358 |

**Note.** Slopes describe relationships between each plot-level thermal metric and log-transformed winter-to-autumn whole-organism BMR change. Analyses were conducted separately for blue tits and great tits across the five forest plots. Inverse-variance-weighted estimates are shown as sensitivity analyses.

Table S6. Complementary analyses of the relationship between daily thermal range and mass-adjusted seasonal BMR change.

Panel A. Unweighted and inverse-variance-weighted analyses.

| Species | n | Slope | SE | 95% CI low | 95% CI high | P | R2 | Pearson r | Spearman rho | Weighted slope | Weighted CI low | Weighted CI high | Weighted P |
|---|---|---|---|---|---|---|---|---|---|---|---|---|---|
| BT | 5 | -0.073 | 0.057 | -0.255 | 0.108 | 0.289 | 0.354 | -0.595 | -0.5 | -0.068 | -0.271 | 0.134 | 0.361 |
| GT | 5 | -0.266 | 0.115 | -0.633 | 0.101 | 0.104 | 0.639 | -0.799 | -0.9 | -0.272 | -0.658 | 0.114 | 0.111 |

Panel B. Leave-one-plot-out analyses.

| Species | Dropped plot | n remaining | Slope | Pearson r | Spearman rho |
|---|---|---:|---:|---:|---:|
| BT | B2 | 4 | -0.057 | -0.438 | -0.2 |
| BT | B5 | 4 | -0.057 | -0.988 | -0.6 |
| BT | P1 | 4 | -0.06 | -0.443 | -0.2 |
| BT | P2 | 4 | -0.103 | -0.707 | -0.6 |
| BT | P6 | 4 | -0.089 | -0.640 | -0.6 |
| GT | B2 | 4 | -0.304 | -0.791 | -1.0 |
| GT | B5 | 4 | -0.294 | -0.950 | -1.0 |
| GT | P1 | 4 | -0.281 | -0.746 | -0.8 |
| GT | P2 | 4 | -0.165 | -0.744 | -0.8 |
| GT | P6 | 4 | -0.277 | -0.773 | -0.8 |

Table S7. Exploratory relationship between LiDAR-derived forest structural complexity and seasonal change in whole-organism BMR.

Panel A. Full five-forest analysis

| Species | n | Slope | SE | 95% CI low | 95% CI high | P | $R^2$ | Pearson r | Pearson P | Spearman rho | Spearman P | Weighted slope | Weighted CI low | Weighted CI high | Weighted P |
|---|---|---|---|---|---|---|---|---|---|---|---|---|---|---|---|
| BT | 5 | -0.050 | 0.044 | -0.189 | 0.089 | 0.334 | 0.305 | -0.553 | 0.334 | -0.900 | 0.083 | -0.058 | -0.198 | 0.083 | 0.284 |
| GT | 5 | 0.063 | 0.042 | -0.071 | 0.197 | 0.231 | 0.428 | 0.654 | 0.231 | 0.600 | 0.350 | 0.067 | -0.062 | 0.196 | 0.197 |

Panel B. Leave-one-plot-out analyses

| **Species** | **Dropped plot** | **n remaining** | **Slope** |
|---|---|---|---|
| BT | B2 | 4 | -0.109 |
| BT | B5 | 4 | -0.023 |
| BT | P1 | 4 | -0.050 |
| BT | P2 | 4 | -0.052 |
| BT | P6 | 4 | -0.044 |
| GT | B2 | 4 | 0.125 |
| GT | B5 | 4 | 0.056 |
| GT | P1 | 4 | 0.063 |
| GT | P2 | 4 | 0.004 |
| GT | P6 | 4 | 0.068 |

**Note.** Slopes describe the relationship between z-standardized LiDAR-derived forest structural complexity and log-transformed winter-to-autumn whole-organism BMR change; slopes therefore represent the change in seasonal BMR response associated with a one-standard-deviation increase in structural complexity.

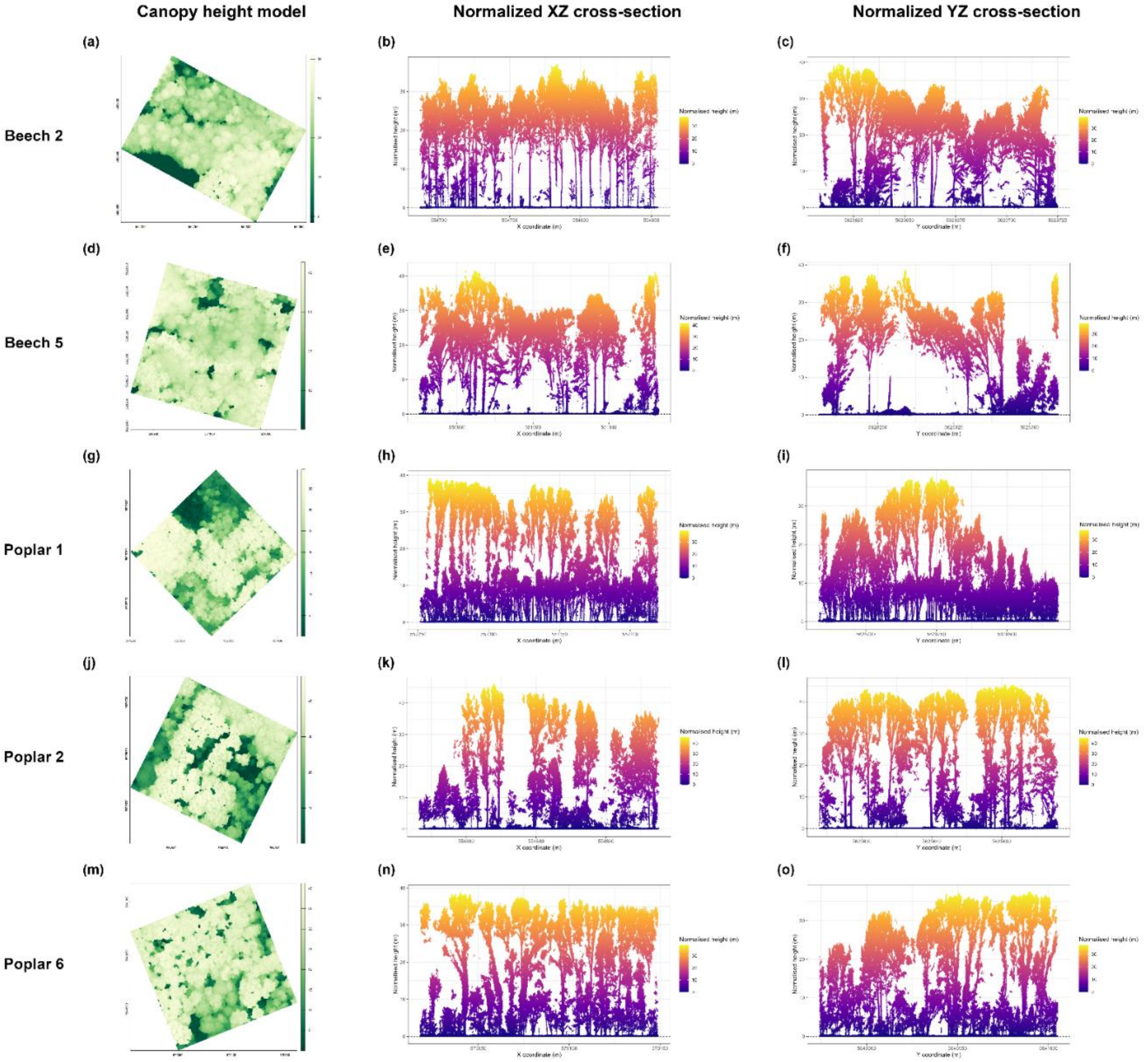



Figure S1. LiDAR-derived visualisations of forest structure across the five study plots (B2, B5, P1, P2 and P6). Canopy-height models (left column) illustrate horizontal variation in canopy height, while height-normalised point-cloud cross-sections along two orthogonal directions (XZ, middle column; YZ, right column) illustrate vertical vegetation structure. LiDAR surveys were conducted during the leaf-off period in March 2026.

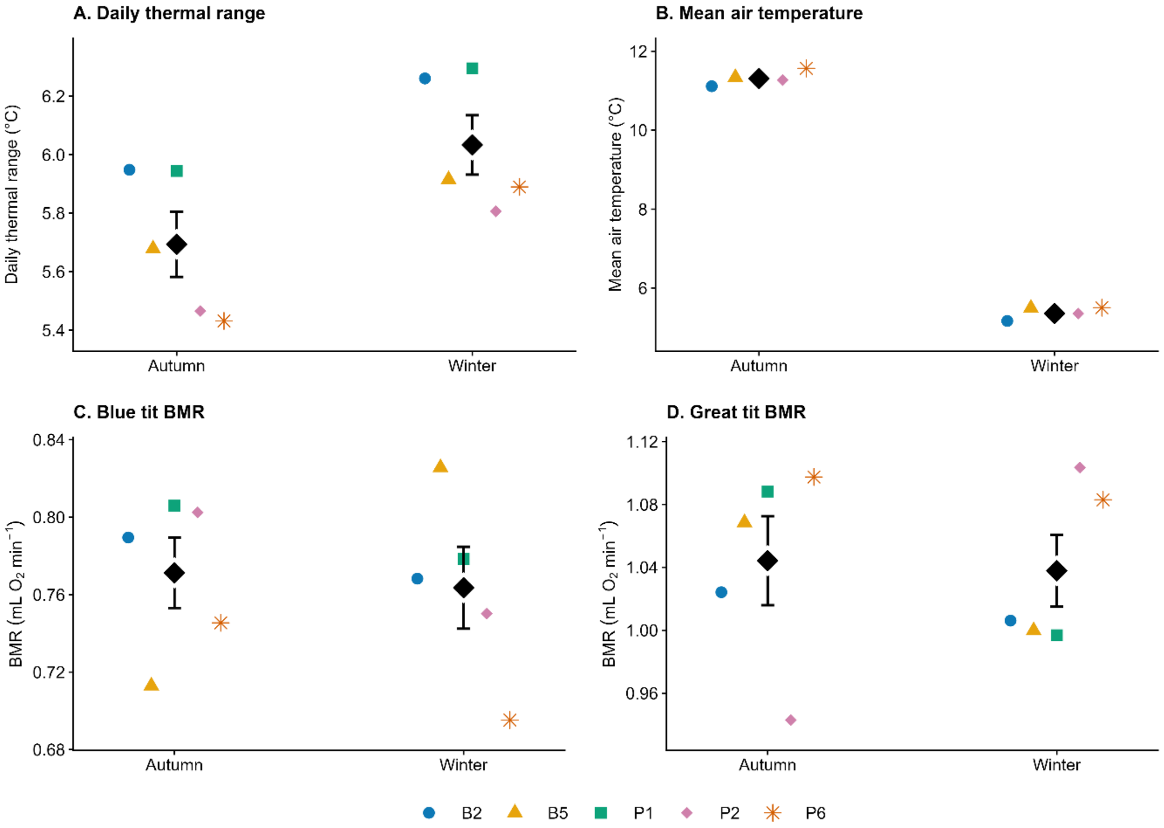


Figure S2. Seasonal variation in microclimatic conditions and basal metabolic rate across five forest plots. (A) Daily thermal range (DTR), (B) mean air temperature, and whole-organism basal metabolic rate (BMR) in (C) blue tits (*Cyanistes caeruleus*) and (D) great tits (*Parus major*) during autumn and winter. Coloured symbols represent individual forest plots, distinguished by colour and shape. Black diamonds indicate the unweighted seasonal means across the five plots, with error bars representing the standard error among plot-level means. Microclimatic values were calculated over 111 autumn days and 79 winter days. BMR values represent observed plot-level means rather than model-adjusted estimates.

#### Molecular sex determination

Sex of blue tits was determined molecularly from breast feathers. DNA was extracted using a NucleoSpin Tissue kit (Macherey-Nagel) following the manufacturer's protocol, with minor modifications. Feather calami were placed in 1.5-mL microcentrifuge tubes and pre-lysed in 180 µL T1 buffer and 25 µL proteinase K at 56 °C for 3 h. Samples were subsequently lysed with 200 µL B3 buffer at 70 °C for 10 min, after which 210 µL of 99% ethanol was added. DNA was bound to silica columns, washed sequentially with 500 µL BW and 600 µL B5 buffer, and eluted in 100 µL BE buffer. Centrifugation steps were performed at 11,000 × *g* according to the manufacturer's instructions. Extracted DNA was amplified by PCR targeting the CHD (chromo-helicase-DNA-binding) genes. Each reaction contained 4 µL Taq Master Mix, 2 µL forward primer, 2 µL reverse primer and 1.5 µL DNA. PCR products were separated by agarose gel electrophoresis. Males (ZZ) were identified by a single amplified fragment, whereas females (ZW) produced two fragments corresponding to the CHD-Z and CHD-W copies.
